# Modular Engineering of *Saccharomyces boulardii* toward Programmable Immunotherapy

**DOI:** 10.64898/2026.12.05.771087

**Authors:** Jaewoo Son, Jouwen Wang, Wanning Wang, Basudeb Mondal, Chi Mai Nguyen, Katherine Rosie Meinzen, Suann Kim, Ryan Nyffeler, John Blazeck

**Affiliations:** School of Chemical and Biomolecular Engineering, Georgia Institute of Technology, Atlanta, GA 30332, USA; Bioengineering Program, Georgia Institute of Technology, Atlanta, GA 30332, USA; Parker H. Petit Institute for Bioengineering and Bioscience, Georgia Institute of Technology, Atlanta, GA 30332, USA; Cancer Technology Innovation Center, Georgia Institute of Technology, Atlanta, GA 30332, USA; Georgia Immunoengineering Consortium, Emory University and Georgia Institute of Technology, Atlanta, GA 30332, USA; Winship Cancer Institute of Emory University, Atlanta, GA 30322, USA

## Abstract

The probiotic yeast *Saccharomyces boulardii* is a promising living therapeutic chassis organism owing to its established safety in humans and capacity for mammalian protein expression. Its potential application in gut immunotherapy motivates the development of programmable antigen recognition, delivery of immunomodulatory proteins, and *in vivo* monitoring. Here, we established a modular engineering framework for *S. boulardii* comprising three independently implemented functional modules: recognition, effector, and reporter. The recognition module enabled functional surface display of single-chain variable fragments (scFvs) and single-domain antibodies (VHHs) targeting multiple tumor-associated antigens and supported T cell signaling through surface-displayed αCD3 scFv. The effector module, after secretory signal peptide engineering, afforded efficient extracellular production of multiple heterologous proteins, including three bioactive cytokines that could suppress colon tumor growth. Finally, intracellular and secretion-associated NanoLuc reporter systems enabled noninvasive detection of yeast-associated bioluminescence and recovery of reporter activity in gastrointestinal samples following oral administration. Collectively, these findings expand the functional programmability of *S. boulardii* and establish a foundation for developing modular yeast-based gut immunotherapies.

**Graphical Abstract:** 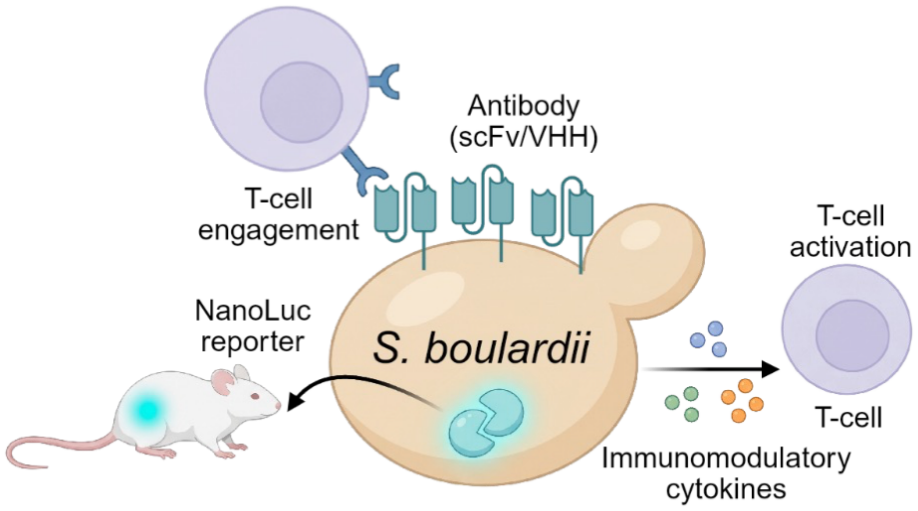

## Introduction

Engineered living therapeutics have emerged as a promising approach for the localized production of biologically active molecules and detection of disease states^1^. Advances in synthetic biology have facilitated the development of such systems by enabling microorganisms to be genetically programmed for diverse functions, including therapeutic protein production, disease-associated signal detection, and reporter production and secretion^2^. Among microbial chassis being explored for these applications, the probiotic yeast *Saccharomyces boulardii* has attracted increasing interest owing to its established history of human use, gastrointestinal tract compatibility, and potential for genetic engineering^3^. Furthermore, as a eukaryotic microorganism, *S. boulardii* possesses the cellular machinery capable of processing and secreting complex proteins, providing advantages for the production and delivery of eukaryotic therapeutic molecules^4, 5^. Indeed, recent advances in synthetic biology have demonstrated the feasibility of engineering *S. boulardii* to produce and deliver therapeutic molecules, such as toxin-neutralizing antibodies for infectious disease treatment^6^, therapeutic peptides for metabolic disorders^7^, anti-inflammatory biologics^8^, and immune checkpoint inhibitors for cancer immunotherapy^9^, highlighting its potential as a genetically tractable chassis for living therapeutics.

Cancer immunotherapy represents a compelling application for programmable living therapeutics. Although chimeric antigen receptor (CAR) T cell therapies have demonstrated clinical efficacy against hematological malignancies, their application to solid tumors remains challenging due to antigen heterogeneity, limited tumor infiltration, and immunosuppressive tumor microenvironments^10^. As an alternative engineering strategy, microorganisms can be engineered to produce therapeutic molecules and modulating antitumor immune responses^11^. Engineered bacterial systems have demonstrated the potential for localized therapeutic delivery and antitumor efficacy^12^, and *S. boulardii* has been tested in gastrointestinal cancer models^9, 13^. Programmable yeast-based systems that combine antigen recognition with localized production of immunomodulatory proteins could provide a complementary approach to cancer therapies, or more generally, to any GI disease with altered immune function. Realizing this strategy requires the ability to express more than individual therapeutic proteins, for instance both of yeast surface displayed antigen-binding proteins and for efficient secretion of therapeutic proteins. In addition, probiotic expression of bioluminescent reporter systems offers an approach to detecting engineered microorganism-signals *in vivo*. Establishing these complementary capabilities within a single probiotic yeast chassis would provide a foundation for developing more sophisticated microbial immunotherapies.

Here, we developed and characterized a modular engineering framework for *S. boulardii* comprising three independently implemented functional modules: recognition, effector, and reporter. First, we established a surface display system supporting the functional presentation of single-chain variable fragments (scFvs) and single-domain antibodies (VHHs) directed against multiple tumor-associated antigens and demonstrated immune cell activation using a display T cell-engaging construct. Second, we compared secretion signal peptides to improve secretion of diverse heterologous proteins and applied the design to generate engineered strains producing immunomodulatory cytokines. The cytokine-rich supernatant from a strain engineered to secrete three cytokines induced T cell activation and demonstrated antitumor activity in a murine tumor model. Finally, we implemented intracellular and secretion-associated NanoLuc reporter systems and showed their utility for detecting engineered yeast *in vivo* and in biological samples. Together, these independently engineered modules establish foundational capabilities toward the development of programmable yeast-based immunotherapies by combining molecular recognition, therapeutic protein secretion, and biological monitoring.

## Results and Discussion

### Engineering Functional Surface Display for Antigen Recognition and T Cell Engagement

Each of our three modules, recognition, effector, and reporter (**Figure 1**), was developed to introduce a distinct biological function into *S. boulardii* probiotic yeast chassis while providing a basis for future adaptation to different therapeutic applications. The recognition module was designed to enable cell-surface presentation of antigen-binding proteins, including scFvs and VHHs, for target-specific molecular recognition and potential immune cell engagement. The effector module was developed to facilitate the secretion of biologically active proteins, including immunomodulatory cytokines, through engineered secretion system. Finally, the reporter module incorporated NanoLuc luciferase expression to enable the detection of engineered yeast-associated signals *in vivo*. By establishing these complementary engineering strategies, we sought to broaden the range of functions that can be programmed into *S. boulardii* and evaluate their potential utility in therapeutic settings.

**Figure 1.**
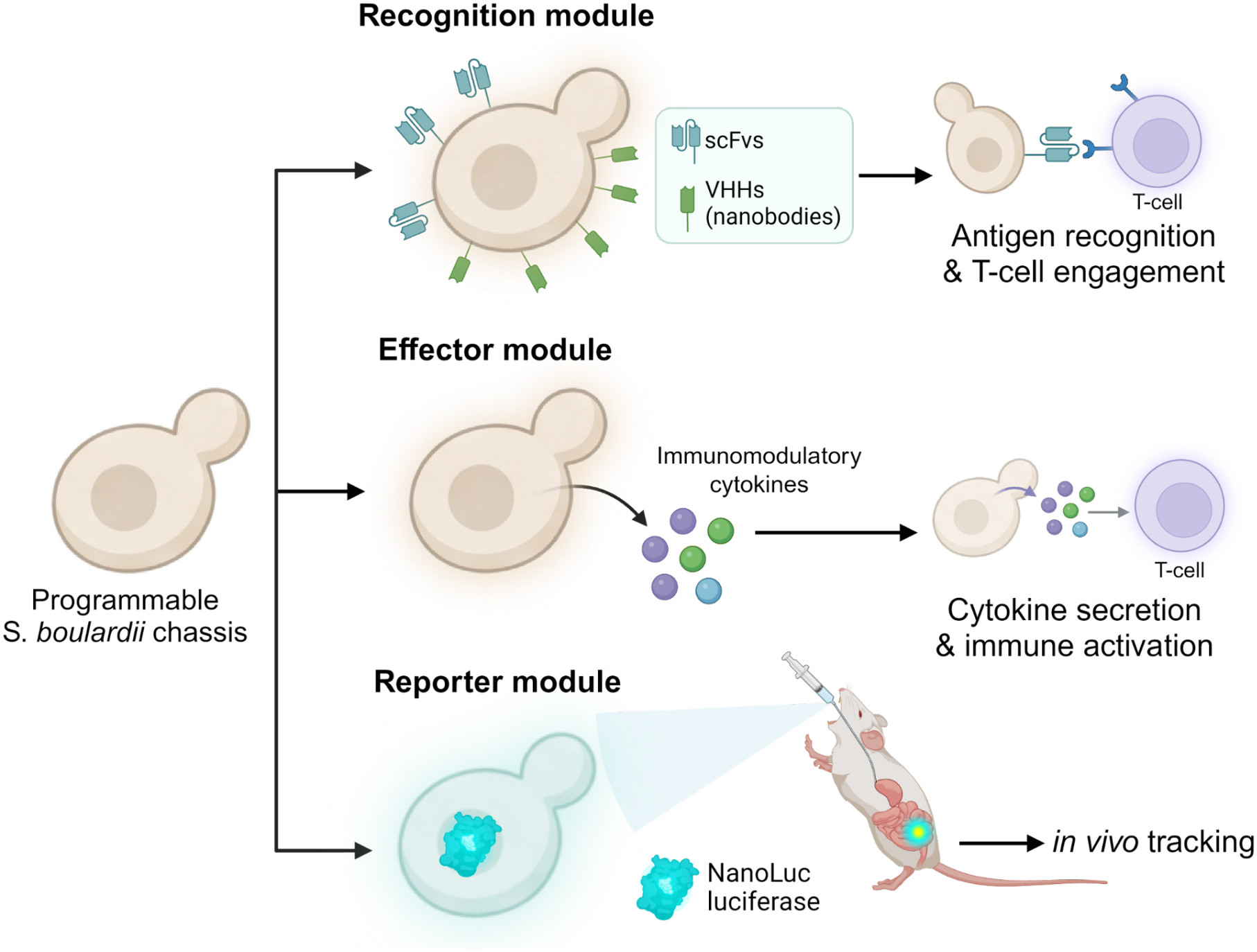
Schematic overview of the modular engineering framework for *S. boulardii*. The platform consists of three independently engineered functional modules: recognition, effector, and reporter. The recognition module enables surface display of antigen-binding proteins, including scFvs and VHHs, for antigen recognition and immune cell engagement. The effector module supports the secretion of immunomodulatory proteins. The reporter module utilizes NanoLuc luciferase expression for *in vivo* reporter detection.

Antibody surface display has previously been demonstrated in engineered *S. boulardii*^14–17^, but here, we sought to evaluate the versatility of the system across multiple tumor-associated antigen targets and binding moieties, as well as its potential to mediate functional interactions with immune cells. To establish antigen recognition in *S. boulardii*, we employed an Aga1–Aga2-based yeast display system in which *Saccharomyces cerevisiae* Aga1 (ScAga1) was genomically integrated into *S. boulardii* to generate a *S. boulardii* strain dubbed Sb-display. We then inserted plasmid-based constructs harboring antigen-binding proteins fused to ScAga2 into the Sb-display strain (**Figure 2A**). Each display cassette used an SRL1 secretion signal and N-terminal FLAG tag and C-terminal HA tags to allow secretion and detection of displayed proteins, whether they retained antigen binding capability or not. This design also accommodated different binding domains, including VHHs, without requiring modification of the underlying display system. We expressed several scFvs and VHHs on the surface of the Sb-display strain targeting a broad range of antigens, including HER2, MSLN, CEA, CD3, LAG-3, PSMA, and extracellular matrix (ECM)-associated antigens. Detectable surface expression was first confirmed by flow cytometry and Anti-FLAG staining, comparing to an empty-vector control (**Figure 2B**). To assess if the recognition domains retained antigen-binding ability when surface displayed, we selected a subset of scFv- and VHH-displaying strains and evaluated their binding to the corresponding biotinylated target antigens using streptavidin–PE detection (**Figure 2C** and **Figure S1**). In the absence of antigen, the engineered strains exhibited minimal background fluorescence. Incubation with the corresponding target antigens resulted in increased binding-associated fluorescence across scFv and VHH constructs, demonstrating presentation of functional recognition domains.

**Figure 2.**
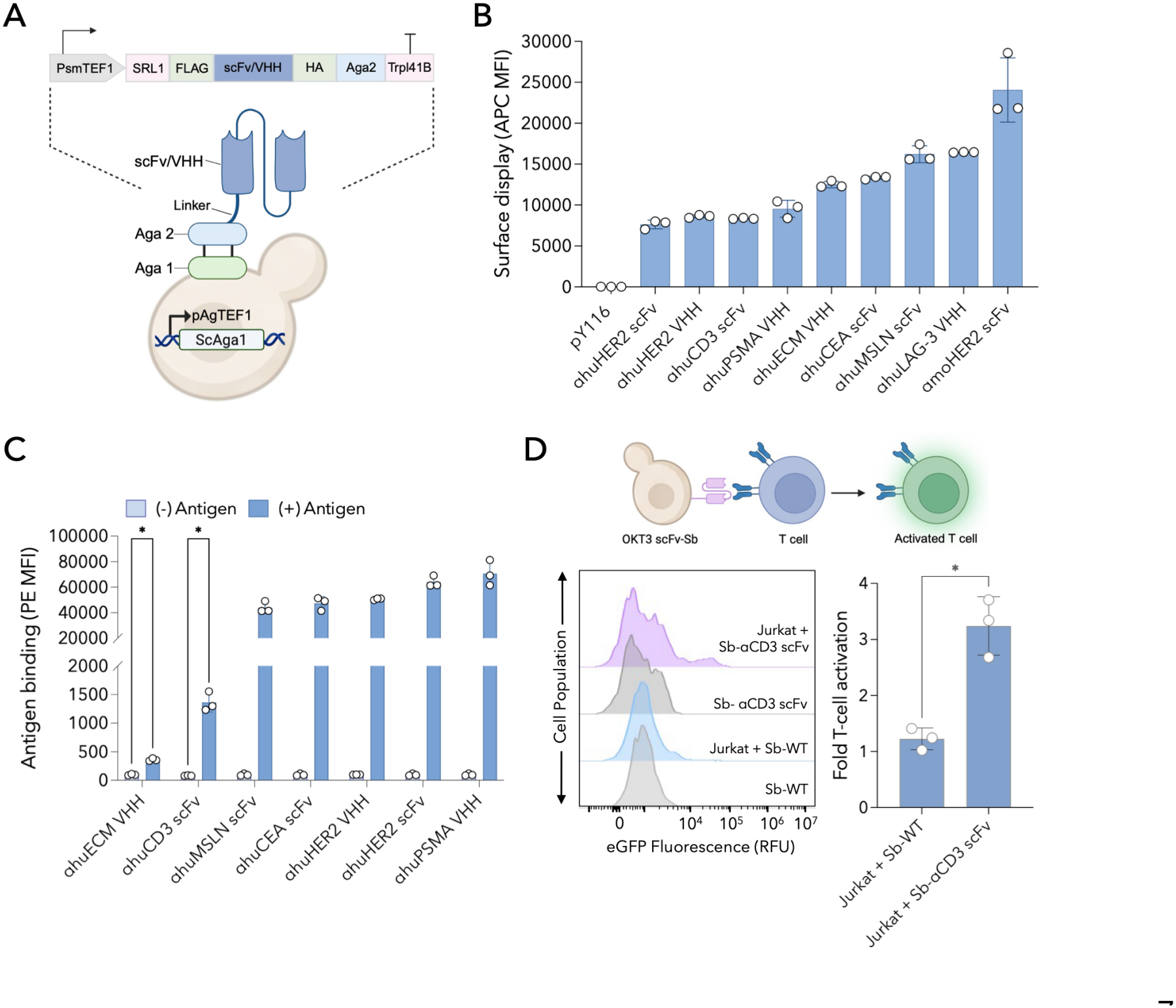
Engineering functional surface display for antigen recognition and T cell engagement in *S. boulardii*. **(A)** Schematic illustration of the Aga1–Aga2-based surface display system in *S. boulardii*. ScAga1 was genomically expressed in the Sb-display strain, while scFv or VHH recognition domains were expressed as plasmid-encoded Aga2 fusion proteins containing the SRL1 secretion signal, FLAG and HA epitope tags, and a flexible linker. **(B)** Surface display of scFv and VHH constructs targeting various antigens, as determined by flow cytometric measurement of APC-conjugated anti-FLAG antibody staining. Surface display levels are expressed as median fluorescence intensity (MFI). **(C)** Antigen-binding of surface-displayed scFvs and VHHs measured by flow cytometry. Engineered *S. boulardii* strains were incubated with or without their corresponding biotinylated target antigens, followed by streptavidin–PE staining. Antigen binding was quantified as PE MFI. **(D)** T cell activation mediated by *S. boulardii* displaying an OKT3-derived anti-CD3 scFv. The schematic illustrates engineered *S. boulardii*-mediated T cell engagement (top). Representative flow cytometry histograms (bottom left) show NFAT–eGFP fluorescence under the indicated conditions. The corresponding bar graph (bottom right) shows fold activation, calculated as the ratio of NFAT–eGFP median fluorescence intensity (MFI) in the presence of yeast to that in the absence of yeast for each corresponding condition. All quantitative data are presented as mean ± SD from three independent biological replicates (n = 3). Statistical significance was determined by one-way ANOVA for **(C)** and an unpaired, two-tailed Student’s t-test for **(D)**. *P < 0.05. scFv, single-chain variable fragment; VHH, variable domain of a heavy-chain-only antibody; HER2, human epidermal growth factor receptor 2; MSLN, mesothelin; CEA, carcinoembryonic antigen; PSMA, prostate-specific membrane antigen; CD3, cluster of differentiation 3; LAG-3, lymphocyte activation gene 3; ECM, extracellular matrix.

We further investigated displayed binders could mediate functional interactions with immune cells. To this end, we engineered *S. boulardii* to display an OKT3-derived anti-CD3 scFv and evaluated its ability to induce T cell signaling using an NFAT–eGFP Jurkat reporter system (**Figure 2D**). Co-culture with engineered *S. boulardii* expressing the anti-CD3 scFv resulted in an increase in Jurkat cell eGFP fluorescence compared with coculture with wild-type yeast control. The observed ∼3-fold increase in Jurkat NFAT reporter activation indicates that the surface-displayed anti-CD3 scFv was capable of stimulating CD3-associated signaling, demonstrating that our engineered recognition/display module can be extended beyond soluble antigen binding to support functional immune cell engagement.

### Engineering a Versatile Protein Secretion System for Immunomodulation in *S. boulardii*

We next sought to establish an efficient secretion system for heterologous proteins. As secretion efficiency is strongly influenced by both the secretion signal and the properties of the target protein^5, 18^, we evaluated two secretion systems incorporating either the SRL1 signal peptide^19^ or the yeast mating factor α (MFα) secretion signal^20^ (**Figure 3A**). We initially assessed the secretion performance of these systems using a panel of protein cargos with diverse molecular characteristics, and saw substantial cargo-dependent differences in extracellular protein production (**Figure 3B**). Still, the SRL1-based signal resulted in low or inconsistent secretion across the tested cargos, whereas the MFα secretion signal markedly improved extracellular protein levels for several proteins. This improvement shows that secretion signal selection can improve extracellular protein production in *S. boulardii* and points to MFα as a useful signal peptide for engineering this yeast chassis.

**Figure 3.**
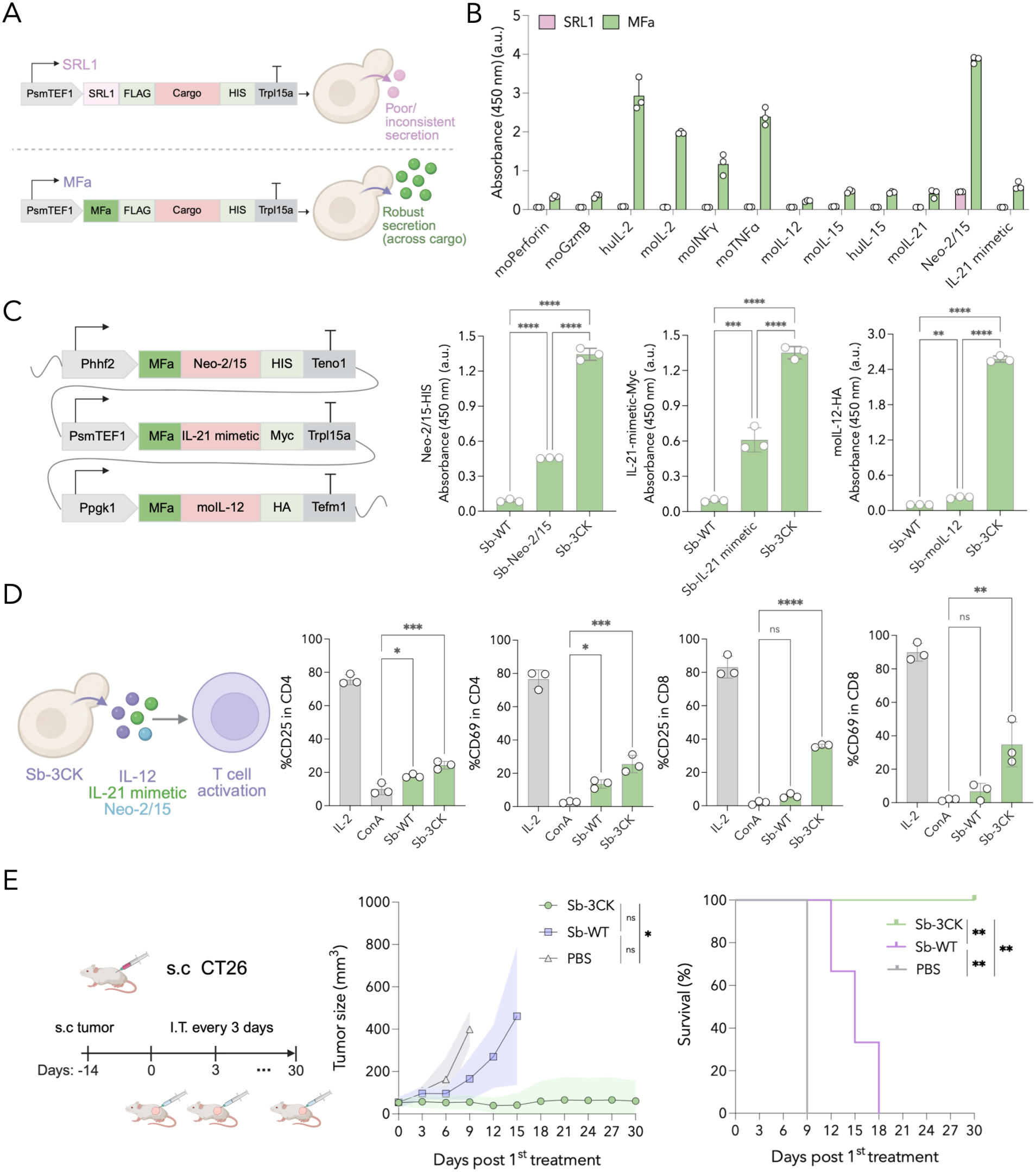
Engineering a cytokine secretion system in *S. boulardii* for functional immunomodulation. **(A)** Schematic illustration of two heterologous protein secretion systems incorporating either the SRL1 signal peptide or the yeast mating factor α (MFα) secretion signal. **(B)** Comparison of extracellular protein production using SRL1- and MFα-based secretion signals across a panel of heterologous proteins. Culture supernatants from engineered *S. boulardii* strains were analyzed by epitope tag-based ELISA. **(C)** Genomic integration and extracellular production of cytokine-based effectors in Sb-3CK. Schematic representation of integrated expression cassettes encoding Neo-2/15, an IL-21 mimetic, and mouse IL-12 (left). Extracellular production was assessed by an epitope tag-specific ELISA (right). **(D)** Evaluation of mouse T cell activation following treatment with culture supernatants from Sb-3CK. Schematic illustration of cytokine-mediated T cell stimulation (left). All experimental groups were stimulated with concanavalin A (ConA, 8 μg/mL). The experimental groups included ConA alone, ConA supplemented with IL-2 (positive control), ConA supplemented with wild-type *S. boulardii* culture supernatant (Sb-WT), and ConA supplemented with three-cytokine-producing *S. boulardii* culture supernatant (Sb-3CK). The proportions of CD25⁺ and CD69⁺ cells within CD4⁺ and CD8⁺ T cell populations were quantified. **(E)** Evaluation of antitumor activity of supernatants in a murine CT26 tumor model. Schematic illustration of the experimental timeline, including subcutaneous implantation (s.c.) of CT26 tumor cells on day -14, followed by intratumoral (I.T.) administration of the indicated treatments every 3 days beginning on day 0 (left). Tumor growth curves (middle). Kaplan–Meier survival curves (right). Data in **(B–D)** are presented as mean ± SD (n = 3). Tumor volumes in **(E)** are presented as mean ± SD (n = 3 mice per group), whereas survival data are shown as Kaplan–Meier curves. Statistical significance in **(C)** and **(D)** and tumor growth in **(E)** was determined by one-way ANOVA. Survival curves were compared using the log-rank (Mantel–Cox) test with Holm–Šídák’s correction for multiple comparisons. Statistical significance is indicated as ns, not significant; *P < 0.05; **P < 0.01; ***P < 0.001; and ****P < 0.0001. The prefixes hu and mo indicate human and mouse protein origins, respectively.

We next selected three stimulatory cytokines with distinct immune-regulatory functions for secretion by *S. boulardii*: Neo-2/15^21^, an IL-21 mimetic (21h10)^22^, and murine IL-12^23^. Neo-2/15 promotes IL-2/IL-15 receptor signaling, the IL-21 mimetic enhances CD8^+^ T cell effector function, and IL-12 supports Th1 responses and IFN-γ production. Notably, both Neo-2/15 and 21h10 exhibit cross-reactivity with human and murine receptors, supporting their application in murine models^21, 22^. To allow co-expression and secretion of three cytokines, we engineered an *S. boulardii* strain (Sb-3CK) harboring three individual cytokine expression cassettes, each of which used the MFα secretion signal but distinct constitutive promoters (**Figure 3C**). To evaluate cytokine production, we measured the extracellular protein levels of Sb-3CK cultures using ELISA assays, comparing to strains harboring single cytokine production cassettes. While individual cytokine-expressing strains exhibited detectable production of their respective proteins compared with wild-type *S. boulardii*, Sb-3CK exhibited significantly higher extracellular levels of all three cytokine-based effectors than each corresponding single-cytokine strain (**Figure 3C**). These somewhat surprising results demonstrate that multiple therapeutic protein expression cassettes can be accommodated within a single engineered yeast strain.

To determine whether the secreted cytokine-effector proteins retained their biological activity, primary murine T cells were treated with culture supernatants collected from Sb-3CK or wild-type Sb, and activation was evaluated by measuring the expression of CD25 and CD69 in CD4⁺ and CD8⁺ T cell populations (**Figure 3D**). Compared with ConA-only control, exposure to cytokine-containing preparations from Sb-3CK resulted in increased expression of activation-associated markers. The increase in activation-associated marker expression was more pronounced in CD8⁺ T cells than in CD4⁺ T cells, suggesting a preferential enhancement of CD8⁺ T cell responses under the conditions examined. This observation is consistent with previous studies demonstrating that IL-21 and IL-15 (of which Neo-2/15 is a mimetic) cooperatively promote CD8⁺ T cell expansion and effector function, with IL-12 providing an additional signal supporting CD8⁺ T cell activation and differentiation^24, 25^. In addition, the IL-21 mimetic 21h10 enhances CD8⁺ T cell effector differentiation and cytotoxic activity^21, 22^.

While we did not see activation marker expression commensurate with standard IL-2 supplementation, we were still interested in if the cytokine-rich supernatant of Sb-3CK could have therapeutic potential. For instance, recombinantly produced Neo-2/15 and IL-12 have been shown to promote antitumor immune responses^21, 23^. Therefore, we tested the impact of Sb-3CK supernatant against murine colorectal CT26 tumors *in vivo*. Following tumor establishment, mice received intratumoral administration of Sb-3CK culture supernatant, wild-type *S. boulardii* supernatant, or of PBS every 3^rd^ day (**Figure 3E**). Compared with the control groups, treatment with Sb-3CK culture supernatant markedly suppressed tumor growth and prolonged survival. These findings demonstrate that *S. boulardii* can be engineered to express and secrete multiple cytokine-based effectors that can elicit antitumor activity *in vivo*. Together, these results establish a secretion engineering strategy for *S. boulardii* that enables extracellular production of diverse heterologous proteins. Importantly, the observed T cell activation and suppression of tumor growth demonstrate the potential therapeutic utility of the engineered secretion module.

### Engineering NanoLuc-Based Reporter Systems for *In Vivo* Detection of *S. boulardii*

For the development of engineered microbial systems for immunotherapy, the ability to monitor their distribution and persistence *in vivo* is important for evaluating their potential as therapeutic delivery platforms. Previous studies have demonstrated the utility of luciferase-based reporters in engineered *S. boulardii* for monitoring biological activity in the gastrointestinal environment^26^. Building on these advances, we implemented complementary intracellular and secretion-associated NanoLuc reporter systems to evaluate tissue-associated bioluminescence, viable yeast recovery, and extracellular reporter activity in cell-free fecal samples following oral administration. We first investigated whether intracellular NanoLuc expression could generate detectable bioluminescent signals following oral administration of engineered yeast (**Figure 4A**). Bioluminescent signals were detected in mice receiving NanoLuc-expressing *S. boulardii* (Sb-Nluc-Intra), whereas minimal signals were observed in the control group (Sb-WT), demonstrating that intracellular NanoLuc expression enables noninvasive *in vivo* visualization of engineered yeast via expressed reporter activity. To characterize the anatomical distribution of yeast and of reporter activity, we collected gastrointestinal organs and associated tissues and quantified NanoLuc luminescence (**Figure 4B**). Strong bioluminescent signals were detected in the cecum and colon, whereas undetectable signals were observed in the pancreas, liver, stomach, and small intestine. The detection of NanoLuc-associated reporter activity in the lower gastrointestinal tract is consistent with previous studies reporting the preferential recovery of orally administered *S. boulardii* from the cecum and colon in mice^27, 28^. We also investigated if observed NanoLuc activity corresponded to the prevalence of viable yeast in each sampled tissues, by counting colony-forming units (CFUs) of dissociated tissues plated on antibiotic plates (**Figure 4C**). Consistent with the distribution of reporter activity, the highest CFU counts were observed in the cecum, followed by the colon, whereas comparatively few viable colonies were recovered from the remaining tissues. The similar anatomical distributions of NanoLuc activity and viable yeast recovery support the utility of intracellular NanoLuc to characterize the gastrointestinal distribution of engineered *S. boulardii*.

**Figure 4.**
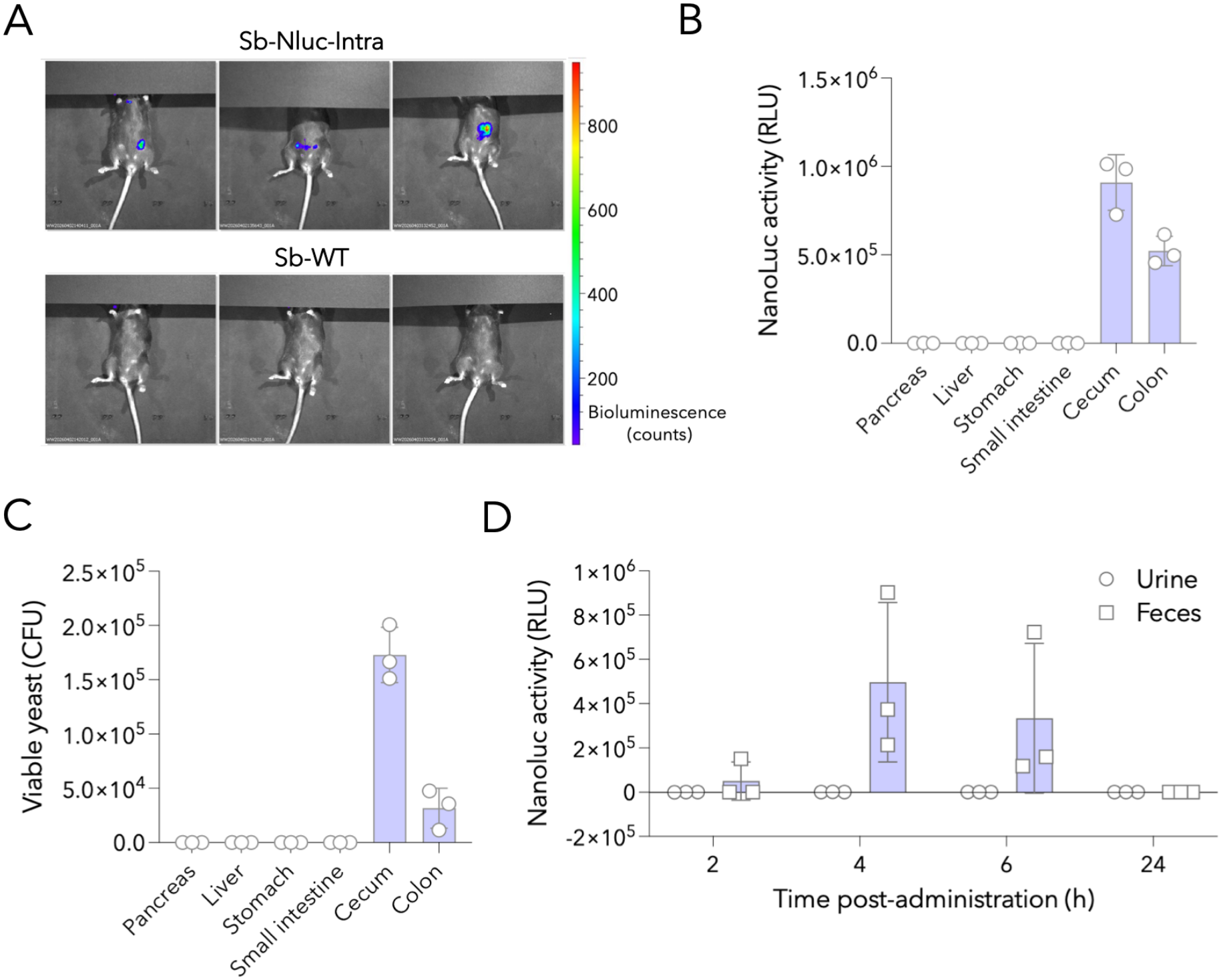
Engineering NanoLuc-based reporter systems for *in vivo* detection and gastrointestinal monitoring of *S. boulardii*. **(A)** Representative *in vivo* bioluminescence images of mice orally administered engineered *S. boulardii* expressing genomically integrated intracellular NanoLuc (Sb-NLuc-Intra, upper row) or wild-type *S. boulardii* (Sb-WT, lower row). Bioluminescence was visualized using an IVIS imaging system following administration of the NanoLuc substrate. The pseudocolor scale represents bioluminescence intensity (counts). **(B)** Distribution of NanoLuc activity across different organs following oral administration of Sb-NLuc-Intra. The pancreas, liver, stomach, small intestine, cecum, and colon were collected and homogenized, and NanoLuc activity was measured using a luminescence assay. Results are expressed as relative light units (RLU). **(C)** Quantification of viable *S. boulardii* recovered from the corresponding organs by CFU analysis. Tissue homogenates were plated on selective agar, and recovered colonies were enumerated to determine viable yeast abundance. **(D)** Detection of NanoLuc activity in urine and fecal samples following oral administration of engineered *S. boulardii* expressing a secreted NanoLuc reporter (Sb-NLuc-Sec). Urine and fecal samples were collected at 2, 4, 6, and 24 h post-administration and filtered through a 0.22 μm membrane prior to NanoLuc activity measurement. Representative *in vivo* bioluminescence images are shown in **(A)**. Quantitative data in **(B–D)** are presented as mean ± SD from three individual mice (n = 3).

We next explored an alternative reporter configuration that allows for NanoLuc secretion. We generated an engineered *S. boulardii* strain expressing secreted NanoLuc and similarly tested if reporter activity could be detected in biological samples following oral administration. Urine and fecal samples were collected at different time points following oral administration and filtered through a 0.22 μm membrane to remove residual yeast cells prior to NanoLuc activity measurement (**Figure 4D**). Substantial luminescent signals were detected in fecal samples, with the highest activity observed at intermediate sampling time points, followed by a marked decrease at 24 h. As expected, urine samples exhibited no appreciable NanoLuc-associated due to the negligible intestinal absorption of intact proteins^29, 30^. Importantly, the detection of NanoLuc activity in fecal samples demonstrates that enzymatically active reporter protein can be recovered from the gastrointestinal environment following oral administration of engineered *S. boulardii*. This finding suggests that secretion-associated NanoLuc reporters may provide a practical approach for monitoring extracellular reporter activity in gastrointestinal samples without requiring direct tissue collection. Although luciferase-based reporters have previously been applied to engineered *S. boulardii* for gastrointestinal monitoring^26^, our complementary intracellular and secreted NanoLuc systems enable the assessment of yeast-associated signals, viable yeast recovery, and extracellular reporter activity following oral administration. Together, these approaches expand the capabilities of engineered *S. boulardii* for evaluating its gastrointestinal distribution and potential therapeutic applications.

## Conclusion

In this study, we developed an engineering framework to expand the functional capabilities of the probiotic yeast *S. boulardii*. Our recognition module enabled the functional surface display of diverse antibody-derived binding domains, including scFvs and VHHs, supported antigen-specific recognition and T cell engagement. Our secretion system facilitated extracellular production of multiple heterologous proteins, demonstrating the adaptability of *S. boulardii* for therapeutic protein expression. Notably, the supernatant of a strain engineered to produce three cytokine-based effectors elicited T cell activation *in vitro* and had antitumor activity in a murine tumor model. Finally, our complementary intracellular and secreted NanoLuc reporter systems enabled noninvasive visualization of engineered *S. boulardii* signals *in vivo* and detection in gastrointestinal samples following oral administration.

Together, these findings continue to advance the versatility of *S. boulardii* as a programmable eukaryotic chassis. Importantly, functional validation of our recognition and effector modules highlights confirmed the biological activity and therapeutic capacity of heterologous expressed proteins rather than focusing solely on their expression or secretion. Furthermore, the development of complementary reporter configurations expands the available approaches for characterizing engineered yeast *in vivo*. While the recognition, reporter, and effector modules were independently evaluated in this study, their integration into a single strain could enhance its therapeutic capacity in disease settings. For instance, a multifunctional *S. boulardii* strain displaying CEA-targeting scFvs could recognize colorectal tumors and locally secrete cytokines or integrated NanoLuc reporter could enable noninvasive monitoring of engineered yeast distribution and extracellular reporter activity. Development of multi-functional probiotic strains will require careful consideration of genetic stability, potential interactions between engineered pathways, and the ability to maintain biological activity under physiologically relevant conditions. Addressing these challenges may enable the development of more sophisticated probiotic yeast platforms capable of coordinating target-specific recognition, localized immunomodulation, and noninvasive monitoring for future gastrointestinal immunotherapy applications.

## Materials and Methods

### Bacterial strains and cultivation

*Escherichia coli* NEB 10-beta (New England Biolabs, Ipswich, MA, USA) was used for routine molecular cloning and plasmid propagation. *E. coli* cells were cultured in Luria–Bertani (LB) medium at 37 °C overnight with agitation. When appropriate, LB medium was supplemented with 34 μg/mL chloramphenicol for plasmid selection. Wild-type *S. boulardii* (ATCC MYA-796) was obtained from the American Type Culture Collection (ATCC, Manassas, VA, USA) and used as the parental strain for genetic engineering. *S. boulardii* cells were routinely cultivated in yeast extract–peptone–dextrose (YPD) medium at 30 °C with shaking at 200 rpm for 16 h. For selection of genetically engineered yeast strains, YPD medium was supplemented with 100 μg/mL nourseothricin (NAT) or 200 μg/mL hygromycin B (HygR), as appropriate. Yeast transformation was performed using a high-efficiency lithium acetate (LiAc)-based transformation method, as previously described^31^. Both plasmid-based expression and genomic integration approaches were employed to generate engineered *S. boulardii* strains. Plasmid-based expression was used for the recognition and individual protein secretion systems, whereas genomic integration was employed to construct the surface display-compatible Sb-display strain, the cytokine-producing Sb-3CK strain, and both NanoLuc reporter strains (Sb-NLuc-Intra and Sb-NLuc-Sec). The yeast strains and plasmids used in this study are summarized in **Table S1** and **Table S2**, respectively.

### Molecular biology

DNA fragments encoding antibody-derived recognition domains, heterologous secretory proteins, and NanoLuc reporters were synthesized by Twist Bioscience (South San Francisco, CA, USA). DNA fragments were amplified by polymerase chain reaction (PCR) using KOD Hot Start DNA polymerase (Sigma-Aldrich), and recombinant plasmids were constructed using Golden Gate assembly. Assembled plasmids were introduced into *E. coli* NEB 10-beta by electroporation for propagation. All plasmids were verified by whole-plasmid sequencing prior to yeast transformation. To establish the surface display-compatible strain Sb-display, DNA fragments containing a NAT resistance cassette and an expression cassette encoding ScAga1 were simultaneously introduced into wild-type *S. boulardii* for genomic integration at the FF21 (YPRCτ13) locus^32^. Transformants were selected on YPD agar supplemented with 100 μg/mL NAT. For surface display of antibody-derived recognition domains, plasmids encoding scFv–Aga2 or VHH–Aga2 fusion proteins were subsequently introduced into Sb-display. The antigen-binding domains used in this study included previously reported scFvs and VHHs targeting HER2, MSLN, CEA, CD3, LAG-3, PSMA, and ECM-associated antigens. Detailed information on the antibody clones is provided in **Table S3**. For the secretion module, wild-type *S. boulardii* was transformed with plasmids encoding individual heterologous proteins. Expression cassettes consisted of the P_SmTEF1_ promoter, either the SRL1 or mating factor α (MFα) secretion signal, an N-terminal FLAG tag, the corresponding protein cargo, a C-terminal epitope tag, and the T_rp15a_ terminator. Most constructs contained a C-terminal His tag, whereas the IL-21 mimetic and selected mouse IL-12 constructs carried Myc and HA tags, respectively, as detailed in **Table S2**. To generate Sb-3CK, three cytokine expression cassettes were integrated into the FF21 (YPRCτ13) locus^32^ of wild-type *S. boulardii*. DNA fragments containing the individual cytokine expression cassettes and a HygR resistance cassette were introduced simultaneously into wild-type *S. boulardii* for genomic integration using the lithium acetate-based transformation method described above. Transformants were selected on YPD agar supplemented with 200 μg/mL HygR. For the reporter module, two NanoLuc expression configurations were constructed through genomic integration into wild-type *S. boulardii*. The intracellular NanoLuc expression cassette was integrated at the FF21 (YPRCτ13)^32^ locus to generate Sb-NLuc-Intra, whereas the NanoLuc secretion cassette was integrated at the FF19 (YORWΔ22)^32^ locus to generate Sb-NLuc-Sec. The engineered strains are summarized in **Table S1**.

### Yeast Surface Display and Antigen-Binding Assay

Sb-display strains expressing surface-displayed scFvs or VHHs were cultivated in YPD medium supplemented with NAT and HygR at 30 °C with shaking at 200 rpm for 16 h. Following overnight cultivation, an aliquot of yeast culture corresponding to approximately 0.6 OD₆₀₀ was collected by centrifugation at 10,000 rpm for 3 min. The harvested cells were washed twice with phosphate-buffered saline (PBS) supplemented with 0.1% (w/v) bovine serum albumin (BSA) to remove residual culture medium. For antigen-binding analysis, washed yeast cells were resuspended in 1 mL of PBS containing 0.1% BSA and the corresponding biotinylated target antigen (ACRO Biosystems, Newark, DE, USA) at a final concentration of 0.1 μg/mL. Samples were incubated for 1 h at room temperature to allow binding between the biotinylated antigens and the surface-displayed scFvs or VHHs. Following incubation, cells were collected by centrifugation and washed twice with PBS containing 0.1% BSA to remove unbound antigens. To simultaneously evaluate surface display and antigen-binding activity, cells were resuspended in 1 mL of PBS containing 0.1% BSA supplemented with streptavidin-conjugated phycoerythrin (SA-PE; Invitrogen, Carlsbad, CA, USA) and allophycocyanin (APC)-conjugated anti-DYKDDDDK (FLAG) antibody (BioLegend, San Diego, CA, USA), each diluted 1:1,000 from the respective stock solution. Samples were stained for 1 h at room temperature, washed twice with PBS containing 0.1% BSA, and resuspended in the same buffer for flow cytometric analysis. Flow cytometric measurements were performed using a Cytek Aurora spectral flow cytometer (Cytek Biosciences, Fremont, CA, USA). Surface expression of scFv/VHH–Aga2 fusion proteins was evaluated using APC fluorescence detected in the R1 channel, whereas antigen-binding activity was assessed using PE fluorescence detected in the YG1 channel. Fluorescence data were analyzed using FlowJo software (BD Biosciences, San Jose, CA, USA), MFI was used for quantitative comparisons of surface display levels and antigen-binding signals. Sb-display cells harboring the empty pY116 vector were included as negative controls to assess background fluorescence and nonspecific antigen binding.

### Detection of Secreted Proteins by ELISA

Engineered *S. boulardii* strains expressing individual secretory proteins or three cytokine-based effectors (Sb-3CK) were cultivated in yeast YPD medium supplemented with 200 μg/mL HygR at 30 °C with shaking at 200 rpm for 16 h. Following cultivation, yeast cultures were centrifuged at 10,000 rpm for 5 min to separate yeast cells from the culture supernatant. The resulting supernatants were subsequently filtered through a 0.22 μm membrane filter to remove residual yeast cells. The resulting supernatants were collected for enzyme-linked immunosorbent assay (ELISA) analysis. For detection of secreted proteins, 200 μL of each culture supernatant was transferred to a Nunc MaxiSorp 96-well plate (Thermo Fisher Scientific, Waltham, MA, USA) and incubated at 37 °C for 2 h to allow protein adsorption onto the plate surface. Following coating, wells were directly blocked with 3% (w/v) BSA in PBS for 2 h at 37 °C without an intermediate washing step. After blocking, wells were incubated with primary monoclonal antibodies recognizing the corresponding epitope tags, including anti-DYKDDDDK (FLAG) antibody (clone FG4R; Invitrogen, Cat. No. 50-112-2715), anti-6x-His antibody (clone 4E3D10H2/E3; Invitrogen, Cat. No. MA1-135), anti-c-Myc antibody (clone 9E10; Invitrogen, Cat. No. MA1980), or anti-HA antibody (clone 2-2.2.14; Invitrogen, Cat. No. PI26183). Primary antibodies were diluted 1:1,000 in PBS containing 1% (w/v) BSA, and 200 μL of the corresponding antibody solution was added to each well. Plates were incubated for 1 h at room temperature. Following primary antibody incubation, wells were washed three times with 200 μL of 1× Tris-buffered saline containing Tween-20 (TBST). Subsequently, 200 μL of horseradish peroxidase (HRP)-conjugated rabbit anti-mouse IgG (H+L) secondary antibody (Invitrogen, Cat. No. 61-652-0), diluted 1:4,000 in PBS containing 1% BSA, was added to each well and incubated for 1 h at room temperature. After secondary antibody incubation, wells were washed three times with 200 μL of 1× TBST. For colorimetric detection, 100 μL of 1-Step Ultra TMB-ELISA substrate solution (Thermo Fisher Scientific) was added to each well and incubated for 20 min. The enzymatic reaction was terminated by adding 50 μL of 2 M sulfuric acid (H₂SO₄) to each well. Absorbance was subsequently measured at 450 nm using a BioTek Synergy HTX multimode microplate reader (Agilent Technologies, Santa Clara, CA, USA). The resulting absorbance values were used to evaluate the relative abundance of secreted recombinant proteins in yeast culture supernatants.

### Mammalian Cell Culture

Human pancreatic adenocarcinoma BxPC-3 cells and NFAT-eGFP Jurkat reporter T cells were used to evaluate tumor cell recognition and T cell activation mediated by engineered *S. boulardii*, respectively. BxPC-3 cells were cultured in cultured in R10 medium, consisting of RPMI-1640 supplemented with 10% fetal bovine serum (FBS) and 1% penicillin–streptomycin, at 37 °C in a humidified incubator containing 5% CO₂. Cells were maintained under adherent culture conditions and passaged as needed to support continued growth prior to functional assays. NFAT-eGFP Jurkat reporter T cells were cultured in complete RPMI-1640 medium supplemented with 10% (v/v) FBS, 100 U/mL penicillin, and 100 μg/mL streptomycin at 37 °C in a humidified incubator containing 5% CO₂, following previously described procedures^33^. Jurkat cells were maintained in suspension culture using non-tissue-culture-treated flasks and routinely passaged to maintain healthy cell growth prior to T cell activation assays. CT26 murine colon carcinoma cells were cultured in RPMI-1640 medium supplemented with 10% (v/v) FBS, 100 U/mL penicillin, and 100 μg/mL streptomycin at 37 °C in a humidified incubator containing 5% CO₂. Cells were maintained under adherent culture conditions and harvested during active growth for subsequent tumor implantation experiments. Mouse splenocytes used for cytokine-mediated T cell activation assays were isolated from C57BL/6 mice and maintained in complete RPMI-1640 medium supplemented with 10% (v/v) FBS, 100 U/mL penicillin, and 100 μg/mL streptomycin at 37 °C in a humidified incubator containing 5% CO₂. Detailed procedures for splenocyte isolation, stimulation, and flow cytometric analysis are described in the Mouse T Cell Activation Assay subsection.

### Jurkat T Cell Activation Assay

NFAT-eGFP reporter Jurkat T cells were maintained in complete RPMI-1640 medium in non-tissue-culture-treated T75 flasks at 37 °C in a humidified incubator with 5% CO₂ until 1.2–1.5 × 10⁷ cells were obtained. Target yeast cells were cultured overnight in YPD medium in 10 mL culture tubes at 30 °C. For the activation assay, NFAT-eGFP reporter Jurkat T cells (1 × 10⁵ cells/well) were co-cultured with target yeast cells (1 × 10⁵ cells/well) in 200 µL of complete RPMI-1640 medium in flat-bottom, clear 96-well plates. After incubation at 37 °C with 5% CO₂ for 20– 22 h, Jurkat T cell activation was assessed by measuring eGFP fluorescence using a Cytek Aurora spectral flow cytometer (Cytek Biosciences).

### Mouse T Cell Activation Assay

Spleens were harvested from C57BL/6 mice and mechanically dissociated through a 70 μm cell strainer to generate single-cell suspensions. Erythrocytes were removed by ACK lysis buffer treatment, and the resulting splenocytes were washed and resuspended in complete RPMI-1640 medium supplemented with 10% (v/v) FBS, 100 U/mL penicillin, 100 μg/mL streptomycin. Cells were seeded at 1 × 10^6^ cells per well in 24-well non-tissue-culture-treated round-bottom plates and stimulated with 8 μg/mL concanavalin A in the presence of the cytokine conditions indicated in **Figure 3D**. After 16 h, cells were washed 2 times with PBS to remove concanavalin A and media, then stained with a fixable viability dye for 20 min followed by fluorophore-conjugated antibodies against CD3-Alexa Fluor 488 (BioLegend), CD4-Spark Plus UV 395 (BioLegend), CD8-BV786 (BD Biosciences), CD69-APC (BioLegend), and CD25-PE (BioLegend) for 30 min at 4 °C in the dark. Stained cells were washed, resuspended in PBS, and analyzed on a Cytek Aurora spectral flow cytometer (Cytek Biosciences). Data were processed in FlowJo software (BD Biosciences). Live singlet CD3⁺ cells were gated and subdivided into CD4⁺ and CD8⁺ populations, within which the frequencies of CD69⁺ and CD25⁺ cells were quantified. Gating was set using unstimulated controls. Animal procedures were approved by the Georgia Tech’s Institutional Animal Care and Use Committee, A100869.

### NanoLuc Bioluminescence Assay

NanoLuc luciferase activity was measured using the Nano-Glo® Luciferase Assay System (Promega, Madison, WI, USA). For cell-based assays, 1 × 10⁶ cells were used per sample. Briefly, 50 μL of each sample was transferred to a white, clear-bottom 96-well plate and mixed with an equal volume of NanoLuc substrate solution prepared in PBS, resulting in a final substrate concentration of 20 μM. After incubation for 3 min at room temperature, luminescence was measured using a Synergy HTX multimode plate reader (BioTek). Luminescence signals were expressed as relative light units (RLU). Following oral administration of engineered *S. boulardii* expressing secreted NanoLuc (Sb-NLuc-Sec), urine and fecal samples were collected at 2, 4, 6, and 24 h post-administration. Fecal samples were homogenized in PBS, and both fecal suspensions and urine samples were filtered through a 0.22 μm membrane prior to luminescence analysis to remove residual cells and particulate matter. NanoLuc activity in the prepared samples was measured as described above.

### Animals and Ethics Statement

Female BALB/c mice (6 weeks old) were obtained from The Jackson Laboratory (Bar Harbor, ME, USA). All animal procedures were approved by the Institutional Animal Care and Use Committee of the Georgia Institute of Technology (protocol no. A100869) and performed in accordance with institutional guidelines.

### CT26 Tumor Model and Treatment

CT26 murine colon carcinoma cells were cultured in RPMI-1640 medium supplemented with 10% (v/v) FBS, 100 U/mL penicillin, and 100 μg/mL streptomycin at 37 °C. Cells were harvested, washed, and resuspended in PBS. Each mouse was inoculated subcutaneously in the right flank with 5 × 10⁵ CT26 cells in 100 μL. Tumor volume was monitored every 3 days using digital calipers and calculated as V = (L × W²)/2, where L and W denote the longest and perpendicular tumor dimensions, respectively. When tumors reached a mean volume of approximately 70 mm³ (day 13 post-inoculation), mice were randomized into three treatment groups (n = 3 per group) receiving intratumoral injection of 100 μL cell-free supernatant from Sb-3CK, an equivalent volume of cell-free supernatant from wild-type *S. boulardii*, or an equivalent volume of PBS. Treatments were administered every 3 days for a total of 10 doses as indicated in **Figure 3E**.

### *In Vivo* Bioluminescence Imaging and Tissue Analysis

Mice were orally administered 1 × 10⁸ cells of engineered *S. boulardii* once daily for four consecutive days. Two hours after the final administration, mice received an intravenous injection of 0.44 μmol of Nano-Glo® Fluorofurimazine In Vivo Substrate (FFz; Promega), followed by whole-body bioluminescence imaging using an IVIS Spectrum CT imaging system (Revvity, Waltham, MA, USA). Five hours after the final yeast administration, mice were euthanized, and the liver, pancreas, stomach, small intestine, cecum, and colon were harvested for *ex vivo* analysis. The collected organs were minced with scissors and mechanically homogenized in 1 mL of PBS using a pellet pestle attached to a handheld motorized homogenizer. Subsequently, 50 μL of each tissue homogenate was subjected to the NanoLuc luciferase activity assay as described above. For the enumeration of viable yeast cells, 1 μL of each tissue homogenate was plated onto selective YPD agar plates supplemented with NAT or HygR, depending on the selection marker carried by the engineered strain. Plates were incubated overnight at 30 °C, and CFUs were subsequently enumerated.

## Author Contributions

J.S. and J.B. conceived and designed the study. J.S. led the overall experimental design and execution of the study. J.S. and J.W. conducted the primary investigation, with additional experimental contributions from W.W. and B.M. C.M.N., K.R.M., S.K., and R.N. contributed to experimental investigations. J.W. and J.S. performed the *in vivo* animal studies. W.W. conducted the NanoLuc reporter-related experiments. B.M. performed the OKT3-mediated T cell activation experiments. J.S. led data analysis, interpretation, and visualization. J.S. wrote the original manuscript with contributions from J.W. J.S., J.W., and J.B. reviewed and edited the manuscript. J.B. supervised the research, provided scientific guidance, and acquired funding. All authors reviewed and approved the final manuscript.

## Acknowledgements

We thank Eric M. Young (Department of Chemical Engineering at Worcester Polytechnic Institute) for the kind gift of the modular plasmid set for tunable yeast gene expression. ChatGPT (OpenAI) was used to assist with English language editing and refinement during manuscript preparation. All content was reviewed and approved by the authors. J.B. acknowledges funding support from the Beckman Young Investigator Award from the Arnold and Mabel Beckman Foundation and from the NIH (Award Number 4DP2CA280622-01).

## Notes

The authors declare no competing financial interest.

## Associated Content

### Supporting Information

Flow cytometry analysis of antigen binding by surface-displayed scFvs and VHHs in engineered *S. boulardii*; Bacterial and yeast strains used in this study; plasmids and genetic constructs for engineering recognition and secretion modules in *S. boulardii*; antigen-binding proteins used in the recognition module.

## References

(1) Cubillos-Ruiz, A.; Guo, T.; Sokolovska, A.; Miller, P. F.; Collins, J. J.; Lu, T. K.; Lora, J. M. Engineering living therapeutics with synthetic biology. Nature Reviews Drug Discovery 2021, 20 (12), 941–960.

(2) Zhao, N.; Song, Y.; Xie, X.; Zhu, Z.; Duan, C.; Nong, C.; Wang, H.; Bao, R. Synthetic biology-inspired cell engineering in diagnosis, treatment and drug development. Signal transduction and targeted therapy 2023, 8 (1), 112.

(3) Ting, T.-Y.; Lee, W.-J.; Goh, H.-H. Bioengineering of probiotic yeast *Saccharomyces boulardii* for advanced biotherapeutics. ACS Synthetic Biology 2025, 14 (9), 3275–3292.

(4) Carvalho, J. P.; Moreno, D. S.; Domingues, L. Genetic engineering of *Saccharomyces boulardii*: tools, strategies and advances for enhanced probiotic and therapeutic applications. Biotechnology Advances 2025, 108663.

(5) Durmusoglu, D.; Al’Abri, I.; Li, Z.; Islam Williams, T.; Collins, L. B.; Martínez, J. L.; Crook, N. Improving therapeutic protein secretion in the probiotic yeast *Saccharomyces boulardii* using a multifactorial engineering approach. Microbial cell factories 2023, 22 (1), 109.

(6) Chen, K.; Zhu, Y.; Zhang, Y.; Hamza, T.; Yu, H.; Saint Fleur, A.; Galen, J.; Yang, Z.; Feng, H. A probiotic yeast-based immunotherapy against *Clostridioides difficile* infection. Science Translational Medicine 2020, 12 (567), eaax4905.

(7) Hedin, K. A.; Zhang, H.; Kruse, V.; Rees, V. E.; Backhed, F.; Greiner, T. U.; Vazquez-Uribe, R.; Sommer, M. O. A. Cold exposure and oral delivery of GLP-1R agonists by an engineered probiotic yeast strain have antiobesity effects in mice. ACS Synthetic Biology 2023, 12 (11), 3433–3442.

(8) Palou, R.; van Der Sloot, A. M.; Fiebig, A. A.; Zangara, M. T.; Sangwan, N.; Sánchez-Osuna, M.; Ilyas, B.; Zubyk, H.; Cook, M.; Wright, G. D. A yeast synthetic biotic platform for delivery of therapeutic nanobodies to ameliorate gastrointestinal inflammation. Disease Models & Mechanisms 2026, 19 (2), dmm052620.

(9) Rebeck, O. N.; Wallace, M. J.; Prusa, J.; Ning, J.; Evbuomwan, E. M.; Rengarajan, S.; Habimana-Griffin, L.; Kwak, S.; Zahrah, D.; Tung, J. A yeast-based oral therapeutic delivers immune checkpoint inhibitors to reduce intestinal tumor burden. Cell chemical biology 2025, 32 (1), 98–110. e117.

(10) Hou, A. J.; Chen, L. C.; Chen, Y. Y. Navigating CAR-T cells through the solid-tumour microenvironment. Nature reviews Drug discovery 2021, 20 (7), 531–550.

(11) Chowdhury, S.; Castro, S.; Coker, C.; Hinchliffe, T. E.; Arpaia, N.; Danino, T. Programmable bacteria induce durable tumor regression and systemic antitumor immunity. Nature medicine 2019, 25 (7), 1057–1063.

(12) Ballister, E. R.; Michels, A.; Vincent, R. L.; Kreindler, L.; Chowdhury, S.; Upadhaya, S.; Saez-Ibanez, A. R.; Tu, T.; Gottweis, J.; Danino, T. The emerging landscape of engineered bacteria cancer therapies. nature biotechnology 2025, 43 (5), 672–676.

(13) Culpepper, T.; Senthil, K.; Vlcek, J.; Hazelton, A.; Heavey, M. K.; Sellers, R. S.; Nguyen, J.; Arthur, J. C. Engineered probiotic *Saccharomyces boulardii* reduces colitis-associated colorectal cancer burden in mice. Digestive diseases and sciences 2025, 70 (7), 2348–2367.

(14) Waldrip, Z. J.; Burdine, L.; Peterson, E. C.; Rainwater, R. R.; Min, Y.; Burdine, M. S. A functional surface display system in *Saccharomyces boulardii* for protein absorption in simulated intestinal fluids. Iscience 2025, 28 (9).

(15) Shin, J.; Lee, G.; Chi, W.-J.; Park, S.; Jin, Y.-S.; Kim, S. R. Engineering *Saccharomyces boulardii* for cell surface display of heterologous protein. Journal of Biotechnology 2025, 397, 44– 50.

(16) Xu, L.; Bai, X.; Jeong, D.; Lee, D.; Semidey, F.; Li, C.; Oh, E. J. Engineering *Saccharomyces boulardii* for enhanced surface display capacity. Microbial Cell Factories 2025, 24 (1), 76.

(17) Han, K.; Park, J. S.; Kim, Y.-W.; Lee, W.; Park, K.; Kim, S.-K. Efficient surface display of single-chain variable fragments against tumor necrosis factor α on engineered probiotic *Saccharomyces boulardii* and its application in alleviating intestinal inflammation *in vivo*. New biotechnology 2025, 86, 107–114.

(18) Kim, H.; Yoo, S. J.; Kang, H. A. Yeast synthetic biology for the production of recombinant therapeutic proteins. FEMS yeast research 2015, 15 (1).

(19) Holec, P. V.; Camacho, K. V.; Breuckman, K. C.; Mou, J.; Birnbaum, M. E. Proteome-Scale Screening to Identify High-Expression Signal Peptides with Minimal N-Terminus Biases via Yeast Display. ACS synthetic biology 2022, 11 (7), 2405–2416.

(20) Brake, A. J.; Merryweather, J. P.; Coit, D. G.; Heberlein, U. A.; Masiarz, F. R.; Mullenbach, G. T.; Urdea, M. S.; Valenzuela, P.; Barr, P. J. Alpha-factor-directed synthesis and secretion of mature foreign proteins in *Saccharomyces cerevisiae*. Proceedings of the National Academy of Sciences 1984, 81 (15), 4642–4646.

(21) Silva, D.-A.; Yu, S.; Ulge, U. Y.; Spangler, J. B.; Jude, K. M.; Labão-Almeida, C.; Ali, L. R.; Quijano-Rubio, A.; Ruterbusch, M.; Leung, I. De novo design of potent and selective mimics of IL-2 and IL-15. Nature 2019, 565 (7738), 186–191.

(22) Chun, J.-H.; Lim, B. S.; Roy, S.; Walsh, M. J.; Abhiraman, G. C.; Zhangxu, K.; Atajanova, T.; Revach, O.-Y.; Clark, E. C.; Li, P. Design of a potent interleukin-21 mimic for cancer immunotherapy. Science immunology 2025, 10 (111), eadx1582.

(23) Tugues, S.; Burkhard, S.; Ohs, I. a.; Vrohlings, M.; Nussbaum, K.; Vom Berg, J.; Kulig, P.; Becher, B. New insights into IL-12-mediated tumor suppression. Cell Death & Differentiation 2015, 22 (2), 237–246.

(24) Zeng, R.; Spolski, R.; Finkelstein, S. E.; Oh, S.; Kovanen, P. E.; Hinrichs, C. S.; Pise-Masison, C. A.; Radonovich, M. F.; Brady, J. N.; Restifo, N. P. Synergy of IL-21 and IL-15 in regulating CD8+ T cell expansion and function. The Journal of experimental medicine 2005, 201 (1), 139–148.

(25) Mescher, M. F.; Curtsinger, J. M.; Agarwal, P.; Casey, K. A.; Gerner, M.; Hammerbeck, C. D.; Popescu, F.; Xiao, Z. Signals required for programming effector and memory development by CD8+ T cells. Immunological reviews 2006, 211 (1), 81–92.

(26) Durmusoglu, D.; Haller, D. J.; Al’Abri, I. S.; Day, K.; Sands, C.; Clark, A.; San-Miguel, A.; Vazquez-Uribe, R.; Sommer, M. O.; Crook, N. C. Programming probiotics: diet-responsive gene expression and colonization control in engineered *S. boulardii*. ACS Synthetic Biology 2024, 13 (6), 1851–1865.

(27) Edwards-Ingram, L.; Gitsham, P.; Burton, N.; Warhurst, G.; Clarke, I.; Hoyle, D.; Oliver, S. G.; Stateva, L. Genotypic and physiological characterization of *Saccharomyces boulardii*, the probiotic strain of *Saccharomyces cerevisiae*. Applied and environmental microbiology 2007, 73 (8), 2458–2467.

(28) Heavey, M. K.; Hazelton, A.; Wang, Y.; Garner, M.; Anselmo, A. C.; Arthur, J. C.; Nguyen, J. Targeted delivery of the probiotic *Saccharomyces boulardii* to the extracellular matrix enhances gut residence time and recovery in murine colitis. Nature Communications 2024, 15 (1), 3784.

(29) Brown, T. D.; Whitehead, K. A.; Mitragotri, S. Materials for oral delivery of proteins and peptides. Nature Reviews Materials 2020, 5 (2), 127–148.

(30) Miner-Williams, W. M.; Stevens, B. R.; Moughan, P. J. Are intact peptides absorbed from the healthy gut in the adult human? Nutrition research reviews 2014, 27 (2), 308–329.

(31) Cazier, A. P.; Son, J.; Yellayi, S.; Chavez, L. S.; Young, C.; Irvin, O. M.; Abraham, H.; Dalvi, S.; Blazeck, J. Generating combinatorial diversity via engineered V (D) J-like recombination in *Saccharomyces cerevisiae*. Nature Communications 2025, 16 (1), 5688.

(32) Bai Flagfeldt, D.; Siewers, V.; Huang, L.; Nielsen, J. Characterization of chromosomal integration sites for heterologous gene expression in *Saccharomyces cerevisiae*. Yeast 2009, 26 (10), 545–551.

(33) Mondal, B.; Haikal, Y. A.; Kwong, G. A.; Blazeck, J. Proteolytic Activation of T Cell Engagers And Bispecific Proteins Using Modular Coiled-Coil Peptides. ACS Chemical Biology 2026, 21 (10), 2774–2786.

