## Supporting Information for "Modular Engineering of *Saccharomyces boulardii* toward Programmable Immunotherapy"

**Author Affiliations**

Jaewoo Son

json87@gatech.edu

John Blazeck
john.blazeck@chbe.gatech.edu

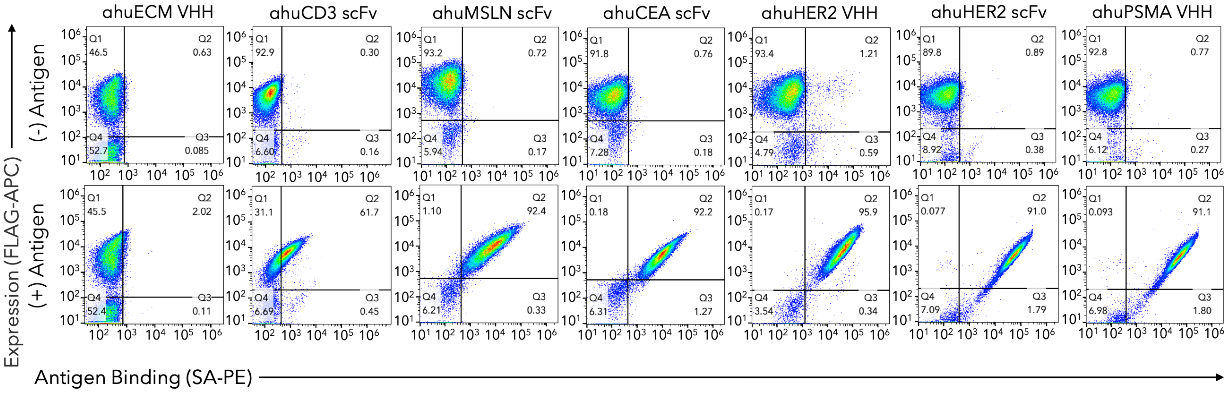


**Figure S1. Flow cytometry analysis of antigen binding by surface-displayed scFvs and VHHs in engineered *S. boulardii*.** Representative flow cytometry plots showing surface expression and antigen-binding activity of selected scFv- and VHH-displaying *S. boulardii* strains in the absence (top) or presence (bottom) of their corresponding biotinylated target antigens. Surface expression was assessed using APC-conjugated anti-FLAG antibody staining, while antigen binding was detected using streptavidin–PE. Fluorescence signals were measured by flow cytometry, with FLAG–APC and SA–PE fluorescence shown on the y- and x-axes, respectively.

**Table S1. Strains used in this study**

| Strain | Description | Source |
|---|---|---|
| *Escherichia coli* NEB 10-beta | Cloning host for plasmid construction and propagation | New England Biolabs |
| *Saccharomyces boulardii* WT | Wild-type strain (ATCC MYA-796) | ATCC |
| Sb-display | FF21 (YPRCτ13)::$P_{GAP}$-Aga1-$T_{ADH1}$, $P_{AgTEF1}$-$NAT^R$-$T_{AgTEF1}$ | This study |
| Sb-3CK | Engineered strain with genomic integration of Neo-2/15, IL-21 mimetic, and mouse IL-12 expression cassettes and a hygromycin B resistance ($HygR^R$) cassette at the FF21 (YPRCτ13) locus | This study |
| Sb-NLuc-Intra | Engineered strain with a genomically integrated cassette at the FF21 (YPRCτ13) locus for intracellular NanoLuc luciferase expression, driven by the $P_{TEF1}$ promoter and $T_{CYC1}$ terminator and carrying a $NAT^R$. | This study |
| Sb-NLuc-Sec | Engineered strain expressing secreted NanoLuc luciferase from a genomically integrated expression cassette at the FF19 (YORWΔ22) locus, driven by the $P_{SmTEF1}$ promoter, MFα signal peptide and $T_{rpl15a}$ terminator, with a $HygR^R$ resistance marker. | This study |

$Nat^R$, nourseothricin resistance; $HygR^R$, hygromycin B resistance.

### Table S2. Plasmids used in this study

| Plasmid | Description | Source |
|---|---|---|
| pY116 | Yeast expression vector, $HygR^R$ | [1] |
| **Recognition module** | | |
| pY116-αmoHER2-scFv | $P_{SmTEF1}$–SRL1–FLAG–αmoHER2 scFv–HA–Aga2–$T_{rpl41B}$, $HygR^R$ | This study |
| pY116-αhuMSLN-scFv | $P_{SmTEF1}$–SRL1–FLAG–αhuMSLN scFv–HA–Aga2–$T_{rpl41B}$, $HygR^R$ | This study |
| pY116-αhuCEA-scFv | $P_{SmTEF1}$–SRL1–FLAG–αhuCEA scFv–HA–Aga2–$T_{rpl41B}$, $HygR^R$ | This study |
| pY116-αhuCD3-scFv | $P_{SmTEF1}$–SRL1–FLAG–αhuCD3 scFv–HA–Aga2–$T_{rpl41B}$, $HygR^R$ | This study |
| pY116-αhuHER2-scFv | $P_{SmTEF1}$–SRL1–FLAG–αhuHER2 scFv–HA–Aga2–$T_{rpl41B}$, $HygR^R$ | This study |
| pY116-αhuLAG-3-VHH | $P_{SmTEF1}$–SRL1–FLAG–αhuLAG-3 VHH–HA–Aga2–$T_{rpl41B}$, $HygR^R$ | This study |
| pY116-αhuECM-VHH | $P_{SmTEF1}$–SRL1–FLAG–αhuECM VHH–HA–Aga2–$T_{rpl41B}$, $HygR^R$ | This study |
| pY116-αhuPSMA-VHH | $P_{SmTEF1}$–SRL1–FLAG–αhuPSMA VHH–HA–Aga2–$T_{rpl41B}$, $HygR^R$ | This study |
| pY116-αhuHER2-VHH | $P_{SmTEF1}$–SRL1–FLAG–αhuHER2 VHH–HA–Aga2–$T_{rpl41B}$, $HygR^R$ | This study |
| **Secretion module** | | |
| pY116-SRL1-moPerforin | $P_{SmTEF1}$–SRL1–FLAG–moPerforin–His–$T_{rpl15a}$, $HygR^R$ | This study |
| pY116-MFα-moPerforin | $P_{SmTEF1}$–MFα–FLAG–moPerforin–His–$T_{rpl15a}$, $HygR^R$ | This study |
| pY116-SRL1-moGzmB | $P_{SmTEF1}$–SRL1–FLAG–moGzmB–His–$T_{rpl15a}$, $HygR^R$ | This study |
| pY116-MFα-moGzmB | $P_{SmTEF1}$–MFα–FLAG–moGzmB–His–$T_{rpl15a}$, $HygR^R$ | This study |
| pY116-SRL1-huIL-2 | $P_{SmTEF1}$–SRL1–FLAG–huIL-2–His–$T_{rpl15a}$, $HygR^R$ | This study |
| pY116-MFα-huIL-2 | $P_{SmTEF1}$–MFα–FLAG–huIL-2–His–$T_{rpl15a}$, $HygR^R$ | This study |
| pY116-SRL1-moIL-2 | $P_{SmTEF1}$–SRL1–FLAG–moIL-2–His–$T_{rpl15a}$, $HygR^R$ | This study |
| pY116-MFα-moIL-2 | $P_{SmTEF1}$–MFα–FLAG–moIL-2–His–$T_{rpl15a}$, $HygR^R$ | This study |
| pY116-SRL1-moIFNγ | $P_{SmTEF1}$–SRL1–FLAG–moIFNγ–His–$T_{rpl15a}$, $HygR^R$ | This study |
| pY116-MFα-moIFNγ | $P_{SmTEF1}$–MFα–FLAG–moIFNγ–His–$T_{rpl15a}$, $HygR^R$ | This study |
| pY116-SRL1-moTNFα | $P_{SmTEF1}$–SRL1–FLAG–moTNFα–His–$T_{rpl15a}$, $HygR^R$ | This study |
| pY116-MFα-moTNFα | $P_{SmTEF1}$–MFα–FLAG–moTNFα–His–$T_{rpl15a}$, $HygR^R$ | This study |
| pY116-SRL1-moIL-12 | $P_{SmTEF1}$–SRL1–FLAG–moIL-12–His–$T_{rpl15a}$, $HygR^R$ | This study |
| pY116-MFα-moIL-12 | $P_{SmTEF1}$–MFα–FLAG–moIL-12–HA–$T_{rpl15a}$, $HygR^R$ | This study |
| pY116-SRL1-moIL-15 | $P_{SmTEF1}$–SRL1–FLAG–moIL-15–HA–$T_{rpl15a}$, $HygR^R$ | This study |
| pY116-MFα-moIL-15 | $P_{SmTEF1}$–MFα–FLAG–moIL-15–His–$T_{rpl15a}$, $HygR^R$ | This study |
| pY116-SRL1-huIL-15 | $P_{SmTEF1}$–SRL1–FLAG–huIL-15–His–$T_{rpl15a}$, $HygR^R$ | This study |
| pY116-MFα-huIL-15 | $P_{SmTEF1}$–MFα–FLAG–huIL-15–His–$T_{rpl15a}$, $HygR^R$ | This study |
| pY116-SRL1-moIL-21 | $P_{SmTEF1}$–SRL1–FLAG–moIL-21–His–$T_{rpl15a}$, $HygR^R$ | This study |
| pY116-MFα-moIL-21 | $P_{SmTEF1}$–MFα–FLAG–moIL-21–His–$T_{rpl15a}$, $HygR^R$ | This study |
| pY116-SRL1-Neo-2/15 | $P_{SmTEF1}$–SRL1–FLAG–Neo-2/15–His–$T_{rpl15a}$, $HygR^R$ | This study |
| pY116-MFα- Neo-2/15 | $P_{SmTEF1}$–MFα–FLAG–Neo-2/15–His–$T_{rpl15a}$, $HygR^R$ | This study |
| pY116-SRL1-IL-21mimetic | $P_{SmTEF1}$–SRL1–FLAG–IL-21mimetic–Myc–$T_{rpl15a}$, $HygR^R$ | This study |
| pY116-MFα-IL-21mimetic | $P_{SmTEF1}$–MFα–FLAG–IL-21mimetic–Myc–$T_{rpl15a}$, $HygR^R$ | This study |

All expression plasmids were constructed using the pY116 yeast expression vector. Recognition constructs were introduced into the engineered *S. boulardii* strain Sb-display, whereas secretion constructs were introduced into wild-type *S. boulardii*. $HygR^R$, hygromycin B resistance; SRL1, SRL1-derived secretion signal; MFα, mating factor α secretion signal; scFv, single-chain variable fragment; VHH, variable domain of heavy-chain-only antibody; hu, human; mo, mouse.

### Table S3. Antigen-binding proteins used in this study

| scFv/VHH | Clone / Variant | Target antigen | Reference / Accession |
| --- | --- | --- | --- |
| αmoHER2 scFv | 1C9 | Mouse HER2 | [2] |
| αhuMSLN scFv | Anetumab (MF-T)-derived | Human MSLN | [3] |
| αhuCEA scFv | Labetuzumab (hMN-14)-derived | Human CEA (CEACAM5) | [4] |
| αhuCD3 scFv | OKT3-derived | Human CD3ε | NCBI: BAA11539.1 (VH) |
| αhuHER2 scFv | Trastuzumab-derived | Human HER2 | NCBI: UWJ08224.1 |
| αhuLAG-3 VHH | W3659-U14T4-derived | Human LAG-3 | [5]; SEQ ID NO: 8 |
| αhuECM VHH | NJB2 | Fibronectin EIIIB (EDB) domain | [6] |
| αhuPSMA VHH | NB7 | Human PSMA | [7] |
| αhuHER2 VHH | 2Rs15d | Human HER2 | [8]; PDB: 5MY6 |

scFv, single-chain variable fragment; VHH, variable domain of a heavy-chain-only antibody; hu, human; mo, mouse; MSLN, mesothelin; CEA, carcinoembryonic antigen; HER2, human epidermal growth factor receptor 2; PSMA, prostate-specific membrane antigen; LAG-3, lymphocyte activation gene 3; ECM, extracellular matrix.

### References


(1) Young, E. M.; Zhao, Z.; Gielesen, B. E.; Wu, L.; Gordon, D. B.; Roubos, J. A.; Voigt, C. A. Iterative algorithm-guided design of massive strain libraries, applied to itaconic acid production in yeast. *Metabolic Engineering* **2018**, *48*, 33–43.

(2) Shabaneh, T. B.; Stevens, A. R.; Stull, S. M.; Shimp, K. R.; Seaton, B. W.; Gad, E. A.; Jaeger-Ruckstuhl, C. A.; Simon, S.; Koehne, A. L.; Price, J. P. Systemically administered low-affinity HER2 CAR T cells mediate antitumor efficacy without toxicity. *Journal for Immunotherapy of Cancer* **2024**, *12* (2), e008566.

(3) Golfier, S.; Kopitz, C.; Kahnert, A.; Heisler, I.; Schatz, C. A.; Stelte-Ludwig, B.; Mayer-Bartschmid, A.; Unterschemmann, K.; Bruder, S.; Linden, L. Anetumab ravtansine: a novel mesothelin-targeting antibody–drug conjugate cures tumors with heterogeneous target expression favored by bystander effect. *Molecular cancer therapeutics* **2014**, *13* (6), 1537–1548.

(4) Sharkey, R. M.; Juweid, M.; Shevitz, J.; Behr, T.; Dunn, R.; Swayne, L. C.; Wong, G. Y.; Blumenthal, R. D.; Griffiths, G. L.; Siegel, J. A. Evaluation of a complementarity-determining region-grafted (humanized) anti-carcinoembryonic antigen monoclonal antibody in preclinical and clinical studies. *Cancer Research* **1995**, *55* (23_Supplement), 5935s–5945s.

(5) Wu, Q.; Zheng, Y.; Chen, Y.; Li, J. Bispecific antibodies against PD-1 and LAG-3. US20220213192A1, 2022.

(6) Jailkhani, N.; Ingram, J. R.; Rashidian, M.; Rickelt, S.; Tian, C.; Mak, H.; Jiang, Z.; Ploegh, H. L.; Hynes, R. O. Noninvasive imaging of tumor progression, metastasis, and fibrosis using a nanobody targeting the extracellular matrix. *Proceedings of the National Academy of Sciences* **2019**, *116* (28), 14181–14190.

(7) Rosenfeld, L.; Sananes, A.; Zur, Y.; Cohen, S.; Dhara, K.; Gelkop, S.; Ben Zeev, E.; Shahar, A.; Lobel, L.; Akabayov, B. Nanobodies targeting prostate-specific membrane antigen for the imaging and therapy of prostate cancer. *Journal of medicinal chemistry* **2020**, *63* (14), 7601–7615.

(8) Vaneycken, I.; Devoogdt, N.; Van Gassen, N.; Vincke, C.; Xavier, C.; Wernery, U.; Muyldermans, S.; Lahoutte, T.; Caveliers, V. Preclinical screening of anti-HER2 nanobodies for molecular imaging of breast cancer. *The FASEB Journal* **2011**, *25* (7), 2433–2446.
